# ExprDecay: Source-Specific Rank-Calibrated Integration of Cross-Context Expression Profiles for Gene-Level Relative RNA Half-Life Ranking

**DOI:** 10.64898/2026.11.30.770108

**Authors:** Turgay Bulut, İlknur Karadeniz, Emre Sefer

## Abstract

**Background:** Cross-context expression profiles may capture gene-level correlates of RNA stability, but heterogeneous sources and scales complicate integration. We developed ExprDecay to integrate public expression atlases and test whether they predict a separately derived, unitless consensus ranking of gene-level RNA half-life.

**Methods:** ExprDecay fits separate Ridge candidates to ordered profiles from the Human Protein Atlas (HPA), Genotype-Tissue Expression (GTEx), and The Cancer Genome Atlas processed with Toil (TCGA/Toil), plus regularized LightGBM candidates to HPA and GTEx. Candidate outputs are calibrated to training-referenced percentiles and combined by a validation-guided convex blend under rotating cross-fitting. We assessed held-out benchmark performance, RNADecayCafe construct validation using frozen ExprDecay ensembles, source ablations, and post hoc context-removal controls.

**Results:** ExprDecay achieved out-of-fold Spearman ***ρ* = 0.857**. A post hoc descriptive component check gave a mean test-fold ***ρ* = 0.857** for the calibrated blend versus **0.845** for the validation-selected best individual candidate. Frozen ExprDecay RNADecayCafe scores correlated with within-cell-line half-life rankings (mean ***ρ* = 0.637**), with agreement persisting after excluding mapped development homologs. Preserving named-context assignment improved held-out agreement relative to the tested context-free controls; removing TCGA/Toil produced the largest conditional loss after ensemble reselection.

**Conclusions:** ExprDecay rankings were associated with relative stability and showed higher held-out agreement than the tested marginal-summary controls. The method is associative, estimates neither absolute nor transcript-specific kinetics, and does not replace turnover assays. Our code is available at https://github.com/turgaybulut/ExprDecay.

## 1 Background

Gene expression depends not only on how rapidly RNA is produced but also on how long each RNA molecule remains in the cell [1]. Messenger RNA half-life describes the time required for half of a transcript population to be degraded. Long-lived transcripts remain available for translation and may accumulate, whereas short-lived transcripts can be removed quickly when a cell changes state. The amount of RNA measured at a particular time reflects both synthesis and degradation: high abundance can result from rapid synthesis, slow degradation, or both. Steady-state abundance alone, therefore, cannot identify either process. Genome-wide measurements nevertheless show that RNA production and turnover jointly shape mammalian gene expression [2, 3].

The half-life of RNA is functionally organized rather than uniform across the transcriptome. Early genome-wide studies found relatively rapid turnover among many regulatory transcripts and greater stability among transcripts involved in biosynthesis and metabolism; related patterns were observed across human and mouse cells [4, 5]. Such an organization provides a biological basis for a gene-level component of stability that can recur across contexts, without implying that half-life is fixed between cell states. Both transcript sequence and the regulatory context contribute. Untranslated-region motifs, codon usage and translation, splice configuration, poly(A)-tail control, RNA structure, and RNA-binding proteins can affect decay, often in context-dependent combinations [6–9]. Sequence models, therefore, ask how much stability information is encoded in the transcript itself. Saluki is a supervised hybrid convolutional-recurrent model trained on consensus human and mouse half-life measurements. It uses the mature mRNA sequence together with coding-frame and splice-site annotations, allowing the model to learn position-dependent associations of codons, splice sites, and RNA-binding motifs with stability [9]. mRNA-LM combines three region-specific language models for the 5*^′^* untranslated region (UTR), coding sequence, and 3*^′^* UTR, pretrained on millions of mRNA sequences from multiple species, into an integrated full-length model that can be fine-tuned for half-life and other mRNA-property tasks [10]. These models provide a distinct sequence-based perspective from the cross-context expression approach evaluated here.

The estimation of transcriptome-wide decay remains experimentally difficult. Transcriptional-shutoff assays measure RNA depletion after inhibiting transcription but can perturb cellular state and have limited resolution for long-lived transcripts. Metabolic labeling separates RNA by age without a global shutoff, whereas nucleoside-recoding methods identify newly synthesized molecules through induced sequence changes; both require protocol-specific kinetic modeling. Steady-state inference avoids direct labeling but depends on assumptions used to separate synthesis, processing, and degradation [3, 11, 12]. Consequently, estimates vary with experimental strategy, cell state, isoform composition, coverage, and processing choices [9, 13]. Agarwal and Kelley compiled 54 human measurements from 19 publications and, after preprocessing and excluding one outlying study, summarized the 39 retained samples as a consensus measure [9]. The resulting endpoint captures relative, gene-level stability shared across studies; it is unitless, not transcript-resolved, and not calibrated in hours.

Steady-state expression atlases are related to this endpoint but are not turnover assays. They record how much RNA is present for each gene in many biological samples or contexts. Abundance and stability can covary because genes participate in shared functional programs, because genetic or regulatory effects on decay can propagate to steady-state RNA levels, and because transcription and degradation can be coupled or compensatory [14, 15]. Coverage and measurement precision can further strengthen the association. Existing computational approaches generally use paired transcriptomic, epigenomic, time-course, or condition-matched measurements to infer synthesis and degradation within a study [12, 16–19]. We instead ask whether a gene’s recurring expression pattern across separately assembled public resources contains transferable information about its relative stability.

The Human Protein Atlas (HPA) is a public resource for studying molecular expression across human tissues, cell types, and established cell lines. Its cell-line component was developed to characterize commonly used experimental models and to compare their expression programs with those of tissues and tumors. We use the HPA v23.0 matrix of 1,206 named cell-line profiles, which integrates HPA-generated and Cancer Cell Line Encyclopedia (CCLE) RNA-sequencing data [20]. For each gene, this source provides an ordered profile showing how strongly it is expressed across a broad collection of in vitro cellular models. Recurrent expression across these models may capture gene function and regulatory programs associated with RNA stability, but it does not provide a half-life measurement for any cell line.

The Genotype-Tissue Expression (GTEx) project was established to characterize gene expression and its genetic regulation across non-diseased human tissues. Its eighth release provides a broad bulk RNA-sequencing atlas spanning many organs and donors [21]. We use the public gene-level matrix of median expression across 54 tissue and cultured-cell contexts. Thus, each GTEx coordinate summarizes the typical expression of a gene in one context rather than representing an individual donor. These profiles describe whether expression is broadly shared or concentrated in particular normal physiological settings, while median aggregation reduces donor-level variation. The Cancer Genome Atlas (TCGA) was created to characterize the molecular features of tumors across many cancer cohorts. We use 10,535 individual TCGA Pan-Cancer expression profiles that were processed uniformly by the Toil RNA-sequencing workflow and distributed through UCSC Xena [22]. Unlike the GTEx tissue medians, each coordinate represents an individual tumor sample, preserving variation among patients and disease contexts. This large sample-level matrix provides the broadest expression view in the study, although any predictive contribution may reflect its dimension, cohort composition, coverage, or preprocessing rather than a specific cancer mechanism.

HPA, GTEx, and TCGA/Toil therefore provide complementary rather than interchangeable information: expression across cell-line models, median expression across largely non-diseased tissues, and expression in individual tumor samples. A gene can have similar average abundance across two resources while showing different patterns in their respective named contexts. The sources also differ greatly in dimensions, biological domains, aggregation, and numerical scales. We therefore developed ExprDecay to fit linear and nonlinear candidates within each source, convert their predictions into training-referenced percentiles, and combine them via validation-guided blending under target-isolated, rotating splits. Cross-source integration begins only after source-specific modeling and calibration, and the fitted objects can be frozen to score loci not used during development.

We evaluate one cross-fitted score per benchmark record, then apply ExprDecay ensembles frozen after development to outcomes from RNADecayCafe, a uniformly processed atlas of RNA half-life estimates across human cell lines [13], at current loci recognized by the Human Gene Nomenclature Committee (HGNC) and absent from model development. Context-removal controls test whether preserving named-context assignment improves prediction beyond marginal expression summaries, and source ablations quantify conditional contributions within the fitted procedure. Released Saluki predictions and checkpoints, published mRNA-LM values, reconstructed partitions from mRNABench, a curated benchmark for mature-mRNA property and function prediction [23], and a post hoc nucleotide-embedding ablation provide scoped sequence-model context rather than a universal modality ranking. Throughout, prediction denotes gene-level association with relative stability, not causal regulation or absolute kinetics.

## 2 Methods

Figures 1-2 summarize the study design and the prediction pipeline.

**Fig. 1.**
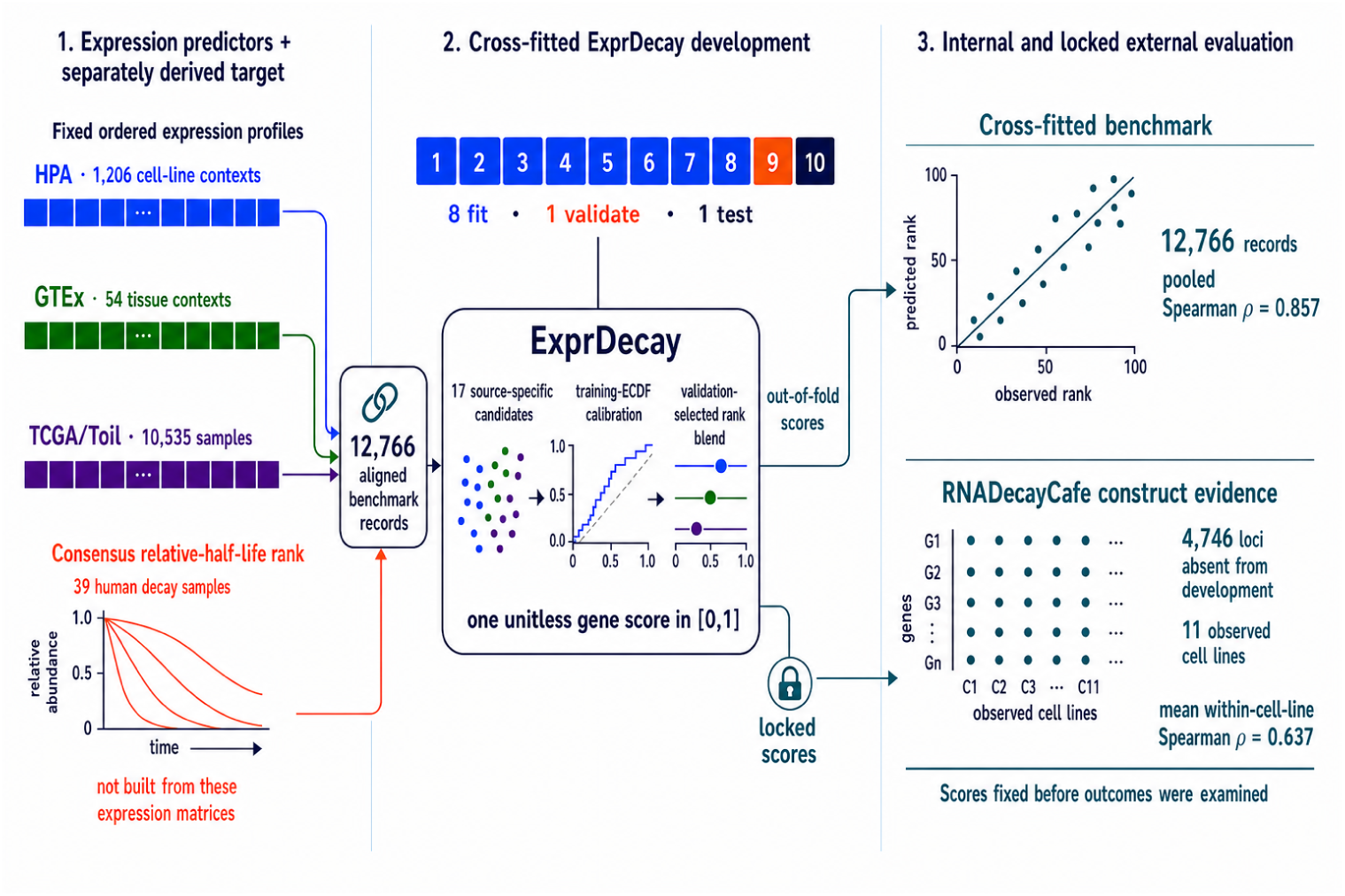
**_Study overview. 1_**_, fixed ordered HPA, GTEx, and TCGA/Toil expression profiles are aligned to a separately derived consensus relative half-life target constructed from measurements in 39 human decay samples; those expression matrices were not reported as inputs to target construction. This alignment yields 12,766 benchmark records._ **_2_**_, ExprDecay is developed under rotating eight-fold-fit, one-fold-validation, and one-fold-test splits; the calibrated 17-candidate blend produces cross-fitted internal scores and frozen ExprDecay scores for loci absent from development._ **_3_**_, internal scores reach pooled Spearman_ *_ρ_* _= 0.857, while fixed scores for 4,746 RNADecayCafe loci across 11 observed cell lines reach mean within-cell-line Spearman_ *_ρ_* _= 0.637; external outcomes are examined only after scoring is fixed._

**Fig. 2.**
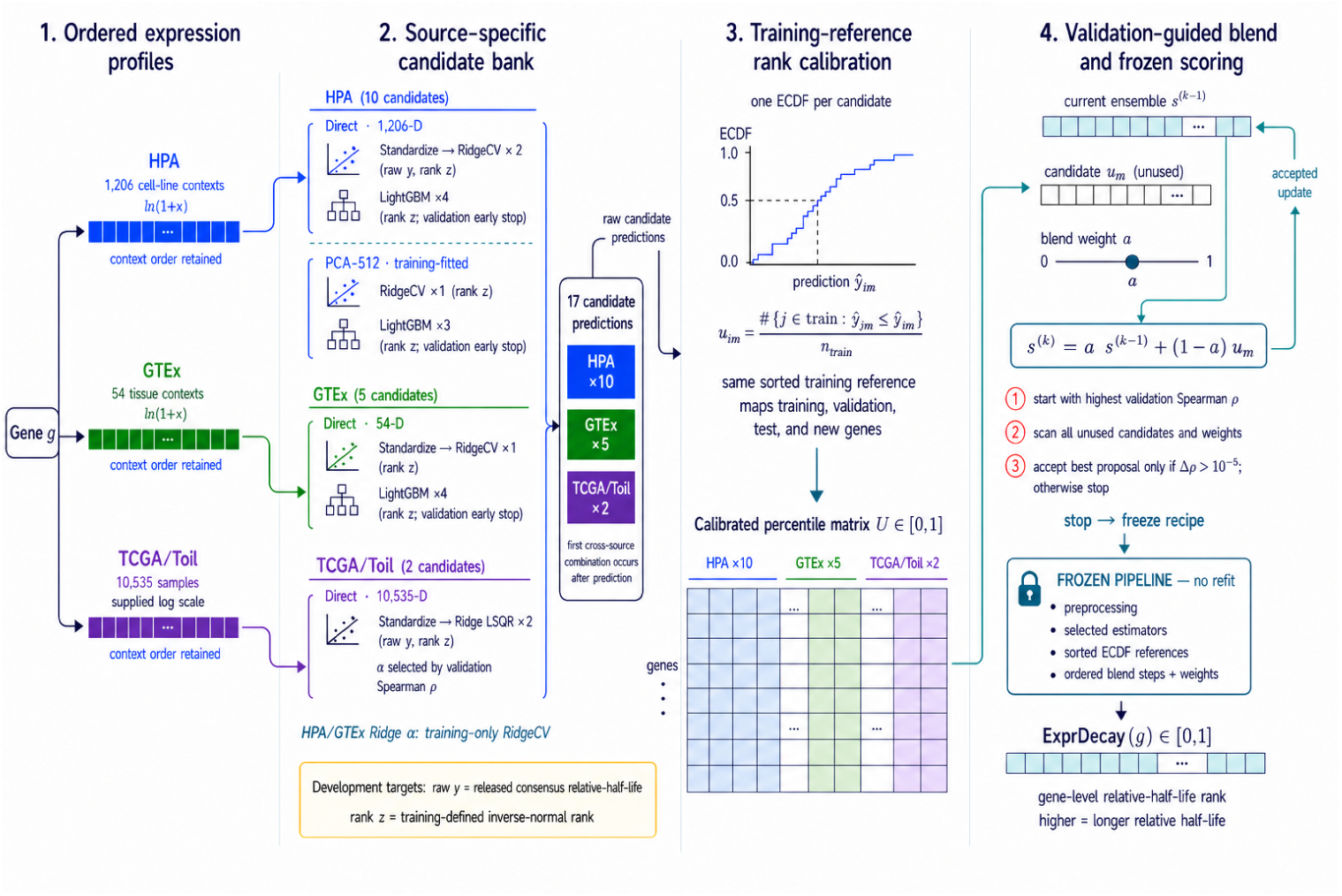
**_ExprDecay model._** _Ordered HPA, GTEx, and TCGA/Toil profiles enter separately fitted source-specific Ridge and LightGBM candidates, with HPA contributing direct and training-fitted 512-component views. The primary library contains ten HPA, five GTEx, and two TCGA/Toil candidates, all fitted to the released or training-defined inverse-normal rank target. Cross-source combination begins only at the prediction level. Each candidate output is mapped through its training-prediction empirical cumulative distribution; validation-Spearman-guided greedy blending then searches unused candidates and weights from 0 to 1 in increments of 0.01, accepting an addition only when validation correlation improves by more than 10_*^−^*^5^_. The selected models, empirical CDF references, and blend recipe are frozen to produce a dimensionless gene-level relative half-life rank score._

### 2.1 ExprDecay definition, representation, and output

In this study, ExprDecay denotes the complete gene-level scoring procedure rather than any individual Ridge or LightGBM learner. For gene *g*, its inputs are three fixed, ordered vectors 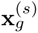 : expression across 1,206 HPA cell-line profiles, 54 GTEx tissue profiles, and 10,535 TCGA/Toil sample profiles. The order of the named contexts is retained within each source. The fixed primary-analysis procedure fits a source-specific candidate library, maps each candidate output to a percentile defined by its training predictions, and selects a convex rank blend by validation Spearman correlation. Selected candidates and weights can differ by rotation. Each fitted ensemble comprises its source-specific preprocessing objects and estimators, sorted training-prediction references, and selected blend recipe.

The primary model contains no inherited raw annotations, transcript sequence features, or supervised sequence-model predictions. ExprDecay returns a single dimensionless score on a relative rank scale; it does not estimate half-life in hours, distinguish isoforms, or predict a separate value for each cell line.

Development used 12,766 benchmark records with a unique exact sequence bridge to an Ensembl gene identifier and an inherited ten-fold assignment. The outcome *y_g_* was the released unitless consensus relative-half-life score. The primary internal endpoint was Spearman correlation between *y_g_* and the pooled set of out-of-fold ExprDecay scores, so the analysis evaluates relative ordering rather than absolute calibration.

### 2.2 Cross-fitted rotating development splits and target isolation

For internal test fold *t*, fold (*t* + 1) mod 10 was reserved for validation and the other eight folds were used for fitting. Thus, the target of every test record was excluded from candidate fitting, preprocessing and target-transform fitting, early stopping, hyper-parameter selection, empirical-CDF construction, and blend selection. Each record received exactly one score from the rotation in which it was the test record. The models were not refitted on the combined training and validation folds before the test prediction.

Candidates used either the released target or a training-defined inverse-normal rank target. For any training, validation, or test value *y_i_*, the latter was

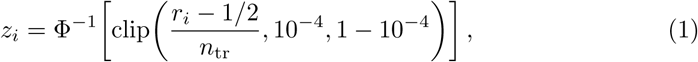

where *r_i_* is the number of training targets less than or equal to *y_i_*, *n*_tr_ is the number of training records, and clip(*x, a, b*) bounds *x* to [*a, b*]. Scaling, principal-component analysis (PCA), target transformation, and all fitted model parameters were recomputed independently from the training records in each rotation.

The inverse-normal transform provides a continuous, approximately Gaussian scale for squared-error optimization while preserving the training-defined target order up to ties. This matches the rank-based primary endpoint without requiring the model output to be calibrated in physical time units. Candidates fitted to the released target retained the alternative outcome parameterization, but all candidate predictions entered cross-source fusion only after training-referenced rank calibration.

### 2.3 ExprDecay source-specific candidate models

The primary library contained 17 candidates, each fitted to one expression source rather than to a concatenation of all three sources. HPA contributed ten candidates: Ridge models for the inverse-normal and released targets; four LightGBM models on the direct 1,206-context profile; a Ridge model on 512 principal components fitted within the training split; and three LightGBM models on those components. GTEx contributed five candidates: one inverse-normal-target Ridge model and four LightGBM models on the 54-context profile. TCGA/Toil contributed two Ridge models, fitted separately to the inverse-normal and released targets.

Ridge regression estimates a dense linear mapping by minimizing 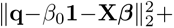 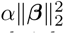, where **q** is the candidate-specific training target and *α* controls coefficient shrinkage. The penalty stabilizes estimation when expression contexts are numerous or correlated. LightGBM instead represents a prediction as an additive ensemble 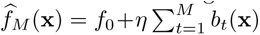, where each regression tree *b_t_* is fitted sequentially to reduce the remaining squared error and *η* is the learning rate. LightGBM bins continuous features into histograms and grows trees leaf-wise, choosing splits that most reduce the objective. Recursive partitions thereby permit nonlinear thresholds and interactions among named contexts without specifying them in advance [24].

Within ExprDecay, LightGBM complexity was limited by small leaf counts, large minimum leaf sizes, low learning rates, *L*_1_ and *L*_2_ penalties, feature and observation subsampling, and validation-fold early stopping. For the HPA principal-component view, PCA computes orthogonal directions from the training expression matrix by singular-value decomposition; the first 512 directions, ordered by explained variance, were retained and supplied either to a standardized Ridge pipeline or directly to LightGBM. Fitting each source separately kept heterogeneous feature spaces and pre-processing distinct until prediction-level calibration. LightGBM seed variants supplied candidate diversity for blending and were not treated as independent experimental repetitions. Ridge, LightGBM, and PCA are standard methods; ExprDecay is defined by their source-specific use with training-referenced calibration, validation-guided blending, and target-isolated rotation.

All Ridge inputs were standardized with training-set parameters. HPA and GTEx Ridge penalties were selected on training records by efficient leave-one-out cross-validation with RidgeCV and its default squared-error criterion over 32 logarithmically spaced values from 10*^−^*^3^ to 10^6^. HPA principal components were fitted directly to the log-transformed training matrix within each rotation; downstream Ridge components were then standardized. TCGA/Toil penalties were selected from *{*10^1^, 10^2^*, . . . ,* 10^7^*}* by validation-fold Spearman correlation. The TCGA/Toil fits used the iterative least-squares solver with at most 2,000 iterations and tolerance 10*^−^*^3^. LightGBM candidates used the default gradient-boosted decision-tree booster and squared-error regression on the training-defined inverse-normal target [24]. The configurations in Table 1 were implementation-locked and held constant across the reported rotations; each rotation used validation-fold squared-error early stopping and predicted at the selected best iteration. The cross-fitted estimate is therefore conditional on the finalized candidate library, not a prospective performance guarantee. Models ran on eight threads. Ridge regression, standardization, and principal component analysis were implemented using scikit-learn [25].

**Table 1.**
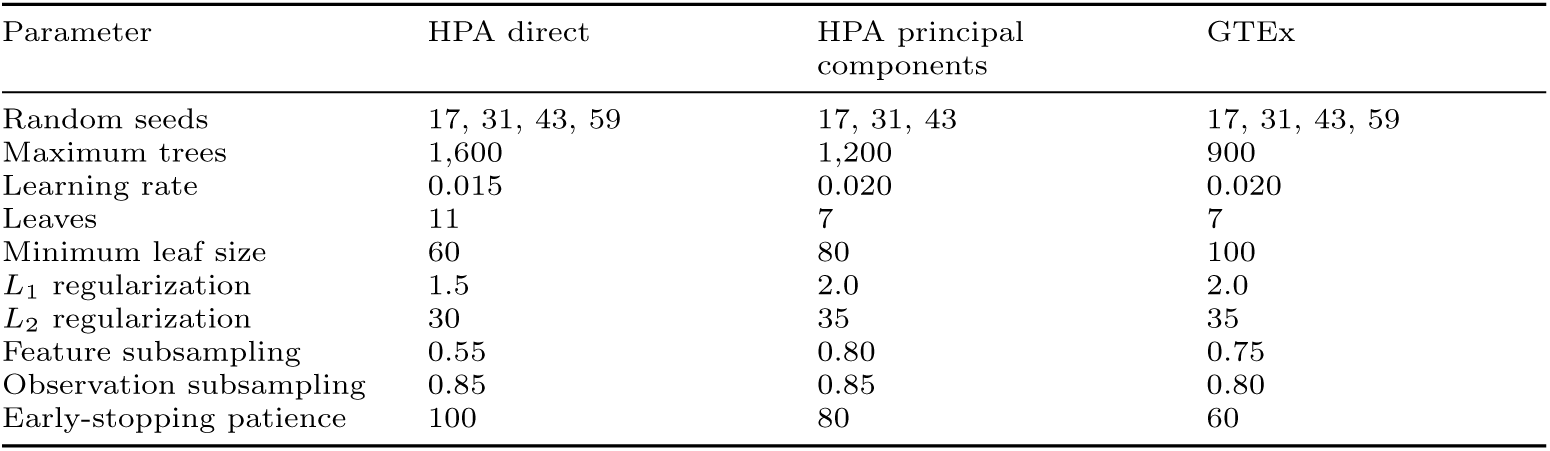
LightGBM candidate specifications. Each candidate used a squared-error regression objective, the training-defined inverse-normal target, validation-fold early stopping, and a bagging frequency of 1.

### 2.4 ExprDecay rank calibration, validation-guided blending, and held-out scoring

Because candidates differed in target scale and model class, their raw predictions were placed on a common rank scale using only the training predictions from the same rotation. This calibration is the interface between the source-specific learners and the ExprDecay fusion: it prevents raw numerical ranges from implicitly determining blend influence and preserves each candidate’s ordering, up to ties. For candidate *m*, the calibrated score for record *i* was the right-continuous empirical cumulative distribution

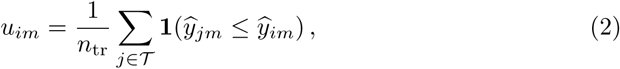

where *T* denotes the training records. The same sorted training-prediction reference was used to calibrate training, validation, test, and later external predictions. This step preserves each candidate’s ordering while making outputs comparable as training-referenced percentiles.

Greedy blending began with the candidate having the highest validation Spearman correlation. At step *k*, every unused candidate *m* and every weight *a ∈ {*0, 0.01*, . . . ,* 1*}* defined the proposal

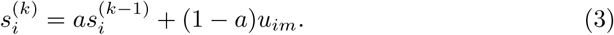

The proposal with the highest validation correlation was accepted only if it exceeded the current value by more than 10*^−^*^5^; otherwise, selection stopped. Exact ties followed the fixed candidate and weight ordering. Equivalently, the accepted recursion for test rotation *t* defines effective weights

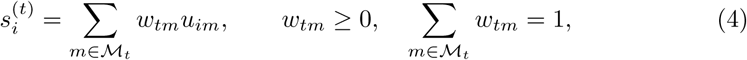

where *M_t_* and *w_tm_* are determined using validation fold (*t* + 1) mod 10 only. The resulting convex blend was evaluated unchanged on test fold *t*. Across the ten rotations, these test-fold predictions form one cross-fitted, test-target-isolated relative-rank score for every benchmark record.

### 2.5 Frozen ExprDecay inference at new loci

Inference at RNADecayCafe genes used a separate development-only ensemble construction. For each validation fold *v*, the other nine benchmark folds fitted the 17 candidates and fold *v* selected the calibrated greedy blend; there was no external test label in this procedure. Each fitted ensemble retained the source-specific preprocessing and estimators, the selected blend steps, and the sorted training predictions required for empirical-CDF calibration. These frozen objects were applied to the external HPA, GTEx, and TCGA/Toil profiles. If 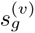 is the frozen prediction from validation rotation *v*, the fixed external score was

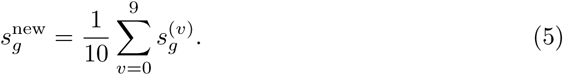

RNADecayCafe outcomes and all quantities derived from them were excluded from target transformation, fitting, early stopping, candidate selection, CDF calibration, blending, and averaging. The same fixed gene score was compared with the outcome ranking within each observed cell line. This design evaluates agreement with related outcomes at new loci; it does not train on the external cohort, estimate a gene-by-cell-line response, or establish transfer to unobserved cell lines.

### 2.6 Development target, identifier alignment, and benchmark population

Agarwal and Kelley assembled gene-level half-life and degradation-rate measurements from 39 human samples, log-transformed them with unit-specific pseudocounts, reversed the sign of studies reporting degradation rates, averaged duplicate identifiers, retained genes measured in at least ten samples, standardized each sample, imputed missing values by iterative principal-component analysis, quantile-normalized sample distributions, and used the first principal component after excluding one outlying study as the consensus relative-half-life score [9]. Larger values denote longer relative half-life. HPA, GTEx, TCGA/Toil, and a separate steady-state-abundance covariate did not enter that published construction, although the contributing measurements can retain abundance-dependent precision. The mRNA-LM release standardized the score over its distributed gene population; we used those unitless values without an additional global transformation.

The mRNA-LM release supplied 12,919 mature-transcript records and ten-fold assignments. Each released mature sequence was formed by concatenating its 5*^′^* UTR, coding sequence, and 3*^′^* UTR. For each Saluki source record, three candidate mature sequences were constructed by concatenating the 5*^′^* UTR, open reading frame, one of the three terminal stop codons, and 3*^′^* UTR. Unique exact one-to-one sequence matches defined the bridge to Ensembl genes. This retained 12,766 records and excluded 153 without a unique bridge; identifiers, targets, and fold assignments were checked against the releases. The bridge established gene identity without re-estimating the outcome.

The complete upstream history of the 23,384 inherited Saluki annotation features was unavailable. They were therefore excluded from ExprDecay, which used only the verified targets, folds, gene mappings, and expression resources. Under current HGNC classification, the 12,766 records represented 12,765 current loci: 12,714 records were protein-coding, 12 non-coding RNAs, 14 pseudogenes, and 26 heterogeneous “other.” One current locus was represented twice through a retired identifier; the released 12,766-record partition remained primary, with post hoc protein-coding and duplicated-locus sensitivities evaluated without refitting.

### 2.7 Expression resources and preprocessing

HPA v23.0 supplied 1,206 cell-line profiles integrating HPA-generated and CCLE expression, GTEx Analysis V8 supplied 54 tissue-median profiles, and the TCGA Pan-Cancer Toil recompute supplied 10,535 sample profiles [20–22]. HPA and GTEx values were transformed as ln(1 + *x*); distributed TCGA/Toil log values were retained. Duplicate source rows for a gene were averaged. After source mapping and reindexing, unmatched identifiers received an all-zero profile.

Before zero filling, source-ID matches/transformed nonzero profiles among the 12,766 development records were 12,732/12,732 for HPA, 12,729/12,721 for GTEx, and 12,766/12,766 for TCGA/Toil. Corresponding counts among the 4,746 all-gene RNADecayCafe genes were 2,805/2,805, 4,602/4,588, and 4,656/4,656. A mapped source row could itself transform to an all-zero profile. For HPA and GTEx, an all-zero final vector therefore does not distinguish source absence from measured zero expression. On the distributed TCGA/Toil scale, zero corresponds to approximately 0.999 transcripts per million and does not denote absence.

A catalog-based overlap audit compared publication identifiers and available database accessions for HPA, GTEx, and TCGA/Toil with those of the 19 human studies contributing to the consensus target. No shared publication or available accession identifier was detected. Accession metadata were incomplete, and a shared cell-line name was not treated as evidence of a shared study; this audit cannot establish complete source independence.

### 2.8 RNADecayCafe cohort, outcome, and estimand

RNADecayCafe gene symbols were mapped to Ensembl identifiers with a fixed HGNC Complete Set snapshot [26]. Approved symbols were preferred; aliases or previous symbols were used only in the absence of an approved match, and ambiguous mappings were excluded. Of 122,235 source rows, 121,103 mapped uniquely. Averaging duplicate gene-cell-line combinations yielded 121,072 observations from 16,941 genes. All source rows had finite, positive values of the primary outcome.

All current HGNC loci represented in development were then excluded. The resulting initial external population contained 17,955 observations from 4,746 genes across 11 cell lines. This population was current-locus-disjoint but not family-disjoint: 1,648 genes mapped to HomoloGene, and 1,297 shared a mapped group with at least one development gene. Incomplete mapping does not establish that the remaining genes are unrelated. Current HGNC classifications were 2,732 protein-coding genes, 1,501 non-coding RNA genes, 401 pseudogenes, and 112 heterogeneous “other” genes. The initial all-gene population was analyzed first. After the marked biotype mismatch with development was recognized (99.6% of development records compared with 57.6% of external genes were protein-coding), a protein-coding analysis of 11,254 observations was added post hoc. The restriction used HGNC annotation rather than outcomes and was not prospectively preregistered.

RNADecayCafe defines unnormalized gene half-life within a cell line as 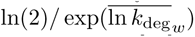, where the overbar is an uncertainty-weighted mean over sample estimates [13]. This was the primary outcome; the analogous dropout-normalized value was a sensitivity outcome. Reads are pooled over the union of annotated exons, so the measurement aggregates the expressed isoform mixture rather than resolving transcript-specific half-lives.

The external estimand was the unweighted arithmetic mean of the 11 within-cell-line Spearman correlations between the fixed ExprDecay gene score and each cell line’s outcome ranking. Observations were not pooled across cell lines, and cell lines were not weighted by gene count. The estimand is conditional on these 11 observed contexts. K562 was examined separately because one source study also contributed to the development consensus [9, 13].

The datasets and analysis populations are summarized in Table 2.

**Table 2.** Datasets, populations, and analysis roles. Expression-resource counts denote the final analysis populations after unmatched source identifiers were zero-filled; pre-zero-fill coverage is reported in the text. RNADecayCafe observations are gene-cell-line pairs. The all-gene population was analyzed first, and the protein-coding population is post hoc. HPA, Human Protein Atlas; GTEx, Genotype-Tissue Expression; TCGA, The Cancer Genome Atlas.

| Resource | Genes or records | Contexts | Analysis role |
|---|---|---|---|
| Consensus relative-half-life outcome distributed with the mRNA-LM benchmark | 12,766 records; 12,765 current loci | — | Development outcome and inherited ten-fold partition |
| HPA v23.0 expression | 12,766 benchmark records; 4,746 external genes | 1,206 | Log-transformed cell-line predictors |
| GTEx Analysis V8 expression | 12,766 benchmark records; 4,746 external genes | 54 | Log-transformed tissue predictors |
| TCGA Pan-Cancer Toil recompute | 12,766 benchmark records; 4,746 external genes | 10,535 | Distributed log-scale sample predictors |
| RNADecayCafe, all-gene population | 4,746 genes; 17,955 observations | 11 cell lines | Initial construct validation at loci absent from development, with partial family and source-study overlap |
| RNADecayCafe, protein-coding population | 2,732 genes; 11,254 observations | 11 cell lines | Post hoc domain-aligned analysis |
| Saluki checkpoint sensitivity | 2,590 genes; 9,613 observations | 11 cell lines | Same-observation technical comparison after annotation and training-proxy exclusions |
| mRNABench context | 12,737 aligned rows; 12,939 reported comparator rows | 10 partitions | Unpaired, nonidentical-row-set context |

### 2.9 Controls, analysis hierarchy, and conditional uncertainty

The headline development analysis was the expression-only 17-candidate stack under the inherited 8/1/1 rotations. The initial external analysis was the all-gene RNADecayCafe population. The sorted-profile, marginal-profile, nonzero-profile, biotype-restricted, mapped-homolog, and nucleotide-embedding analyses were post hoc unless otherwise stated. The fold means, sample standard deviations, ranges, and counts of positive fold differences are descriptive because the training sets overlap. They are not independent-replicate inferences.

#### Descriptive best-single comparator

As a post hoc, fold-conditional comparator, the individual candidate with the highest validation Spearman correlation in each primary rotation was evaluated unchanged on the corresponding test fold. Its mean test-fold correlation was compared descriptively with that of the calibrated blend; no candidate was selected using test targets, and no model was refitted. This comparison was not an independent significance test or evidence of general superiority.

#### Context and summary controls

The capacity-matched context-identity control sorted every gene’s values in ascending order separately within HPA, GTEx, and TCGA/Toil, then reran the same 17-candidate pipeline with the same folds, transformations, hyperparameters, early stopping, and blending. Sorting preserves every value, source dimension, and within-gene marginal distribution but removes the association between a value and its named biological context. This control was specified after inspection of simpler summary baselines and is post hoc.

The mean-only baseline averaged each source profile, converted the three source means to training-defined percentiles, and fitted Ridge regression to training-target percentiles with fixed *α* = 1. The post hoc marginal-profile control discarded context identities and retained seven summaries per source: mean, standard deviation, 25th, 50th, and 75th percentiles, nonzero fraction, and *s* = (*n −* 1)*^−^*^1^ *∑_j_* (1 *− x_j_/* max *x*), with *s* = 0 for an all-zero profile. Its 21 features were separately mapped to training-defined percentiles and fitted by Ridge regression to training-target percentiles with fixed *α* = 1, without validation-label selection.

A post hoc source-availability control used three indicators for whether the final source profile contained any nonzero values. Because zero-filling and a measured all-zero profile are indistinguishable, these indicators serve as coverage proxies. Internal models used fixed *α* = 1 and development labels only. For RNADecayCafe, ten fixed-penalty models were trained on the development records, omitting one rotating fold, and their external predictions were averaged; external labels were not used.

Negative controls permuted targets, independently permuted each source matrix across genes, substituted Gaussian random features, or used record-order and deterministic gene-identifier encodings. These models followed the same split and training logic but were ineligible for the focal ensemble. They detect gross alignment, permutation, or order artifacts; they do not prove correct mapping or exclude family leakage. LightGBM stability was examined with designated seeds 17, 23, and 47 on the fixed folds while retaining overlapping fixed candidate seeds; these runs assess selection stability rather than independent experimental replication. Post hoc error diagnostics used fixed out-of-fold scores and did not inform fitting or selection.

For external reference, three label-free summaries used mean TCGA/Toil expression, the unweighted mean of the three source means, or the unweighted mean of three source-specific percentile ranks. The percentile-rank summary was calculated jointly over benchmark and eligible external genes and is therefore transductive. Target and feature permutations used one seed-17 realization across folds. Gaussian controls used 64 or 256 features; the identifier/order control used five order features and 16 deterministic hash-derived encodings.

#### Source ablations

Removing one expression source or retaining selected source combinations reused the same folds, training-defined transformations, candidate procedures, validation selection, CDF calibration, and blending. Because the candidate library and blend were reselected after each removal, ablation differences reflect conditional predictive contributions within this procedure and do not isolate the biological effects of individual tissues, cell lines, or cohorts.

#### Conditional uncertainty and homology scope

Benchmark intervals used 2,000 bootstrap samples of 8,866 units. Records with a unique HomoloGene assignment were resampled by group; other records were clustered by current HGNC locus [27, 28]. Each replicate recomputed pooled out-of-fold correlations and paired differences from locked predictions. Of 6,624 mapped benchmark records in 2,725 groups, 5,710 records from 1,939 groups belonged to groups spanning more than one inherited test fold. Clustered resampling represents this mapped dependence in the interval calculation, but does not make the evaluation family-disjoint or remove homologs from training.

External intervals also used 2,000 samples of HomoloGene groups, where current and mapped HGNC loci were used, otherwise carrying each sampled unit jointly across its available cell-line rows. The outcome-prediction pairs remained attached; models, transformations, selection, cohort construction, and the observed cell-line set were not regenerated. These percentile intervals are conditional on the locked predictions and the observed cohorts. They exclude model-refitting, benchmark-adaptive development, alternative mappings or analysis choices, dataset ascertainment, and sampling of new studies or cell lines; no multiplicity adjustment was applied to secondary contrasts. Distinct deterministic offsets from seed 17 were used for family-clustered external sensitivities.

### 2.10 Scoped sequence-model analyses

Sequence analyses were kept separate from the primary ExprDecay definition. Comparisons fall into three distinct categories: a post hoc sequence-candidate ablation on the inherited benchmark; same-row contrasts using released Saluki predictions or checkpoints, sometimes with unequal or incompletely known training universes; and published mRNA-LM or mRNABench values on nonidentical populations. These categories do not form a joint model ranking.

#### Frozen nucleotide-embedding ablation

Exact mature sequences for the 12,766 benchmark records were encoded with the pretrained, 50-million-parameter Nucleotide Transformer v2 multi-species nucleotide language model at pinned Hugging Face revision 81b29e5 [29]. Sequences were divided into non-overlapping windows of at most 5,970 nucleotides, keeping each window within 1,000 tokens. All nucleotides were included, although 6-mers crossing window boundaries were absent. Final-layer states were averaged over non-padding tokens and combined across windows in proportion to the token count, yielding a single frozen 512-dimensional vector per record. Within each inherited rotation, a standardized Ridge probe was fitted to the training-only inverse-normal target, and its penalty was selected on the validation fold from 19 logarithmically spaced values between 10*^−^*^3^ and 10^6^. The probe was evaluated alone and as an 18th candidate in the otherwise unchanged calibrated blending procedure. The expression baseline was recomputed and required to reproduce the locked scores before comparison.

#### Published and same-row benchmark context

“Saluki” denotes the complete six-track model with nucleotide, coding-frame, and splice-site inputs; “Saluki (no splice-site track)” denotes the published ablation. Published mean test-fold Spearman values of 0.696 for mRNA-LM and 0.675 for Saluki without the splice-site track were retained as unpaired context [9, 10]. For the same-row internal contrast, released Saluki test predictions were aligned to the 12,766 ExprDecay records. Held-out membership matched after a cyclic fold-number shift. For each record, the five released predictions associated with its held-out fold were averaged. No Saluki model was retrained or converted for this analysis. Each complete Saluki cycle contained 12,968 predicted genes, including 202 outside the ExprDecay-aligned set; the contrast therefore uses identical evaluation rows but unequal released training universes.

#### Eligibility-restricted reconstructed-input Saluki comparison

The external technical comparison averaged 50 released human Saluki checkpoints, comprising five independently trained models for each of ten test folds. Keras weights were loaded into a PyTorch implementation of the same architecture with gated recurrent unit (GRU) gate reordering [30]. Across all checkpoints, comparison with released held-out predictions covered 97.5%-98.6% of the corresponding rows; minimum Pearson and Spearman agreement were 0.999997 and 0.999993, the largest mean absolute error was 0.00446, and the largest absolute error was 0.0153. This validates checkpoint conversion, not the reconstructed external transcripts or comparative performance in a representative population.

External transcripts were constructed with GenomeKit 7.5.0 from GENCODE v29 on GRCh38.p12 [31, 32]. Eligible transcripts had exon and coding-sequence annotations whose 5*^′^* UTR, coding segment, and 3*^′^* UTR spanned the mature transcript; coding length was at least three nucleotides and divisible by three. The transcript with the longest coding sequence was selected, with ties broken by spliced length and transcript identifier. This deterministic rule cannot reconstruct Saluki’s Ensembl v83 transcript choices [9]. Among 12,979 usable genes in the released feature set, all three transcript regions matched for 11,596 (89.3%). In an 11,402-row sequence-exact audit, the coding track matched for all rows and the splice track for 11,401; the discrepant locus was absent from the scored external cohorts.

Inputs used four nucleotide tracks, one coding-frame track, and one splice-site track. Sequences longer than 12,288 positions were truncated from the 5*^′^* end, and shorter sequences were 3*^′^* zero-padded. Valid inputs were obtained for 2,803 of 4,746 external genes; 1,890 lacked a compatible transcript, and 53 were absent from GENCODE v29. Of the valid inputs, 240 were truncated. Excluding 213 genes present in the released Saluki human feature set, used only as a proxy for historical training membership, left 2,590 genes and 9,613 observations for the primary same-row comparison. This exclusion cannot establish complete disjointness from Saluki’s historical training labels. The full 2,803-gene eligible cohort, K562 exclusion, and protein-coding restriction were technical sensitivities. Table 3 separates adapter fidelity from cohort eligibility.

**Table 3.** Saluki reconstruction and comparator-cohort flow. Adapter fidelity and external eligibility are separate branches. Exclusion counts from the 4,746-gene cohort are mutually exclusive; the released feature set is only a proxy for historical training membership.

| Audit branch | Stage | Count | Interpretation |
|---|---|---|---|
| Adapter fidelity | Converted checkpoints matched to released predictions | 50 | Minimum Pearson *r* = 0.999997 |
| Adapter fidelity | Saluki feature-set genes with usable annotations | 12,979 | GENCODE v29 reconstruction could be attempted |
| Adapter fidelity | Exact match for all three reference transcript regions | 11,596 | 89.3% of usable genes matched in all three transcript regions |
| Adapter fidelity | Sequence-exact rows audited | 11,402 | 11,401 exact on both auxiliary tracks |
| External eligibility | External RNADecayCafe cohort | 4,746 | Starting external population |
| External eligibility | No compatible annotated transcript | 1,890 | Excluded before Saluki scoring |
| External eligibility | Absent from GENCODE v29 | 53 | Excluded before Saluki scoring |
| External eligibility | Valid reconstructed Saluki input | 2,803 | All-eligible sensitivity cohort |
| External eligibility | Present in Saluki feature-set proxy | 213 | Excluded from the comparator subset |
| External eligibility | Eligibility-restricted comparator subset | 2,590 | 9,613 gene-cell-line observations |

#### mRNABench partition reconstruction

The mRNABench analysis followed its reported partitioning procedure and used the HomoloGene map distributed with Orthrus v1.0 [23, 27]. Mapped groups were kept within one role, with approximately 70%, 15%, and 15% of records allocated to training, validation, and test sets in each of ten replicate splits. Exact mature-sequence alignment retained 12,737 rows. Of these, 6,638 had HomoloGene assignments and no mapped group crossed roles; 6,099 unmapped rows could not be family-blocked. Historical row assignments were unavailable, so we reconstructed the published procedure rather than the original partitions. ExprDecay used the same candidate and validation-selection logic on each reconstruction. Pearson correlation follows mRNABench reporting; across-split variation is descriptive. Published results on 12,939 rows are unpaired context, not a superiority test.

### 2.11 Software

Analyses used Python 3.13.11, LightGBM 4.6.0 [24], NumPy 2.4.6, scikit-learn 1.9.0 [25], and SciPy 1.18.0. Saluki inference used h5py 3.16.0 and PyTorch 2.13.0; GenomeKit 7.5.0 was used for sequence construction. Nucleotide Transformer inference used PyTorch 2.13.0 and Transformers 4.57.6.

## 3 Results

Results are presented in the order of the evidence hierarchy: the cross-fitted benchmark endpoint; controls and source ablations that characterize the expression signal; RNADecayCafe evaluation using frozen ExprDecay ensembles; and, last, scoped sequence-model comparisons. “Internal” and “external” describe data flow, not complete family or study independence.

### 3.1 Cross-fitted benchmark performance

Across 12,766 benchmark records, ExprDecay achieved pooled out-of-fold Spearman *ρ* = 0.857 (conditional 95% mapped-family/current-locus-clustered interval, 0.849-0.864). The descriptive mean test-fold correlation was 0.857 with sample standard deviation 0.009. This estimate is conditional on the inherited, non-family-disjoint folds, the locked predictions, and the observed benchmark.

The validation-selected best individual candidate achieved a descriptive mean test-fold *ρ* = 0.845, compared with 0.857 for the calibrated blend, a mean within-rotation difference of 0.012. These fold-level values are descriptive because the training sets overlap; no independent inferential comparison was made.

### 3.2 Named-context signal, controls, and source contributions

Post hoc controls and source ablations are summarized in Table 4. The context-removal controls were substantially weaker than ExprDecay. Sorting every gene’s values within each source and rerunning the capacity-matched 17-candidate procedure reduced pooled correlation to 0.552. The 21-feature marginal-profile Ridge reached 0.540, the fixed mean-only three-source Ridge reached 0.458, and the three-indicator nonzero-profile control reached 0.006. Preserving named-context assignment therefore improved held-out agreement relative to these tested context-free representations.

**Table 4.** Internal benchmark performance, controls, and source ablations on 12,766 records. Bold marks the primary ExprDecay result; unrounded correlations were used to distinguish the displayed tie. Fold means and sample standard deviations are descriptive because training sets overlap.

| Method | Pooled OOF *ρ* | Mean fold *ρ*± SD |
|---|---|---|
| **ExprDecay** | **0.857** | **0.857** ± 0.009 |
| Without GTEx | 0.857 | 0.857 ± 0.010 |
| Without HPA | 0.848 | 0.847 ± 0.011 |
| Without TCGA/Toil | 0.766 | 0.766 ± 0.012 |
| Sorted-profile ExprDecay (post hoc) | 0.552 | 0.552 ± 0.021 |
| Marginal-profile Ridge (post hoc) | 0.540 | 0.540 ± 0.023 |
| Mean-only three-source Ridge | 0.458 | 0.458 ± 0.020 |
| Nonzero-profile-indicator Ridge (post hoc) | 0.006 | 0.035 ± 0.019 |

Removing TCGA/Toil reduced pooled correlation by 0.091 (conditional 95% mapped-family/current-locus-clustered interval, 0.084-0.097). Removing HPA reduced it by 0.009 (0.007-0.011), whereas removing GTEx changed it by 0.00005 (*−*0.00011-0.00023). Removing TCGA/Toil, therefore, produced the largest conditional loss after ensemble reselection; removing HPA produced a smaller loss, and removing GTEx produced no measurable change. These differences do not identify unique effects of particular biological contexts.

Post hoc diagnostics showed lower resolution among low-expression genes: mean absolute rank-score error was 0.164 in the lowest TCGA/Toil-expression quintile and 0.079 in the highest, with corresponding Spearman correlations of 0.611 and 0.854 (Figure 3). No diagnostic stratum informed fitting or selection. All four negative-control stacks were near zero, with mean fold correlations from *−*0.036 to *−*0.017. The protein-coding sensitivity retained 12,714 records and yielded a pooled *ρ* = 0.858. Excluding both records at the sole duplicated current HGNC locus left 12,764 records and an unchanged rounded value of 0.857. These checks address gross permutation, order, or duplicated-locus artifacts; they do not prove identifier correctness or family independence.

**Fig. 3.**
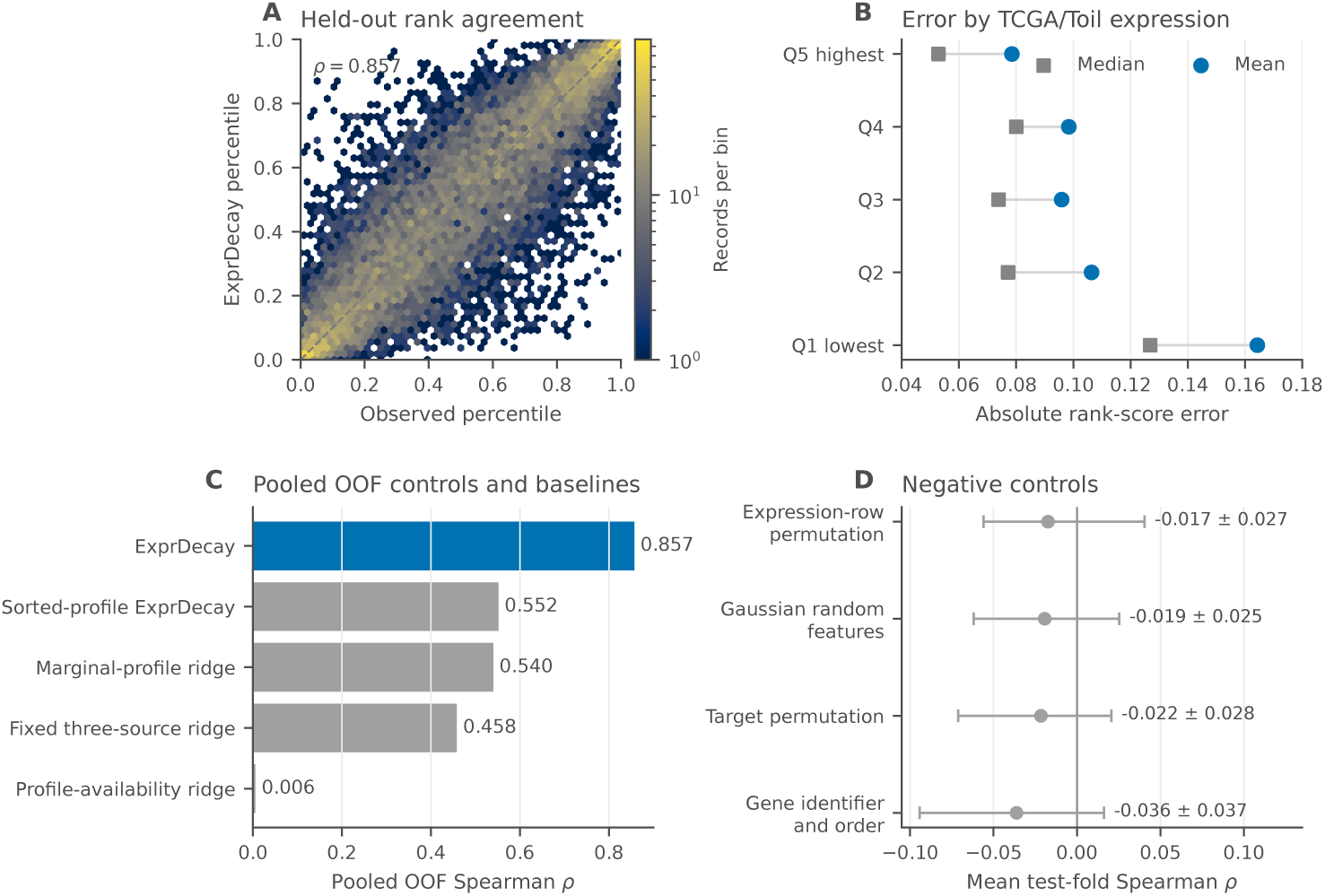
**_Held-out agreement and benchmark controls for 12,766 records._** _The endpoint is Spearman agreement with the unitless consensus relative-half-life score._ **_A_**_, pooled observed and ExprDecay out-of-fold rank percentiles; color denotes records per hexagonal bin._ **_B_**_, median (squares) and mean (circles) absolute rank-score error within TCGA/Toil expression quintiles (_*_n_* _= 2,554 for Q1 and_ *_n_* _= 2,553 for Q2-Q5); connecting lines are not uncertainty intervals._ **_C_**_, pooled out-of-fold correlations on identical records. The sorted-profile control preserves every value and dimension while removing named-context assignment; the marginal-profile control retains 21 context-free summaries; the fixed three-source Ridge uses only source means; and the nonzero-profile control retains three coverage proxies._ **_D_**_, mean correlations for one fixed realization of each negative control across the ten inherited folds; whiskers show the full fold range, and labels show mean_ *_±_* _sample standard deviation, not confidence intervals or empirical null distributions._

The catalog audit found no shared publication or available database accession identifier between the three expression resources and the 19 human studies underlying the consensus outcome. Because accession metadata were incomplete, and overlapping biological contexts do not identify data provenance, complete source independence remains unestablished.

### 3.3 RNADecayCafe evaluation using frozen ExprDecay ensembles

The initial RNADecayCafe analysis included 4,746 genes at current HGNC loci absent from development. Across 17,955 gene-cell-line observations, the unweighted mean of the 11 within-cell-line Spearman correlations was 0.637 (family-clustered conditional 95% interval, 0.617-0.656; Figure 4A). Individual cell-line correlations ranged from 0.456 to 0.717 (Figure 4B). The cohort was current-locus-disjoint but retained partial mapped-family overlap and one known K562 source-study overlap.

**Fig. 4.**
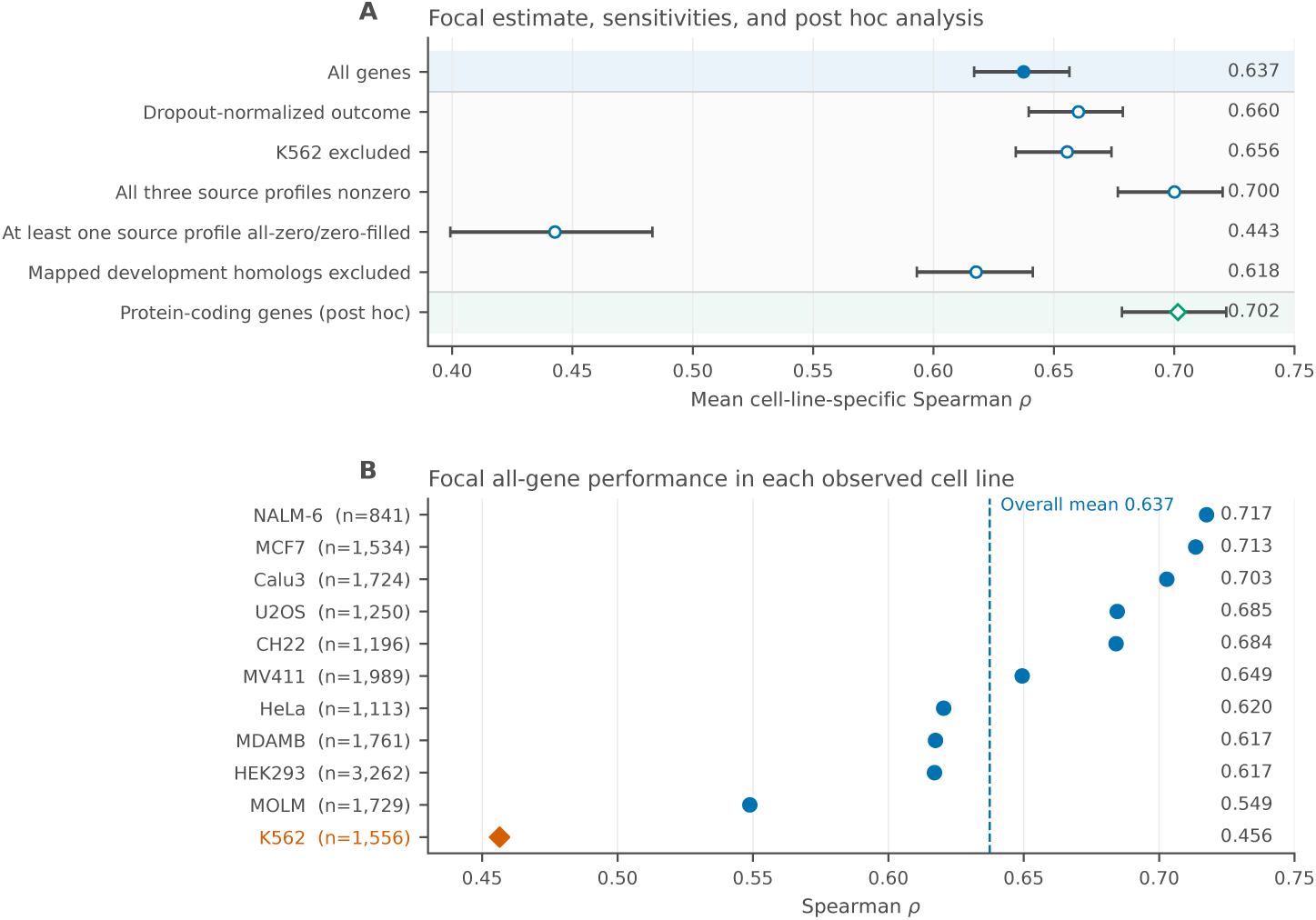
**_RNADecayCafe construct validation._** _The initial all-gene population contains 17,955 gene-cell-line observations from 4,746 genes at current HGNC loci absent from development. The endpoint is the unweighted mean of within-cell-line Spearman correlations against unnormalized gene-level half-life ranks._ **_A_**_, the filled blue circle marks the initial all-gene mean, open blue circles show all-gene sensitivities, and the open teal diamond denotes the post hoc protein-coding population. The two nonzero-profile strata serve as coverage proxies because an all-zero measured profile cannot always be distinguished from zero-filling. Whiskers are conditional 95% intervals from 2,000 bootstrap samples of mapped-family/current-locus units; outcome-prediction pairs are resampled together without model refitting._ **_B_**_, descriptive correlations and gene counts in the 11 observed cell lines; the dashed line is their unweighted mean, and the orange diamond identifies the known K562 source-study overlap. This evaluates related fixed-context outcomes, not the exact development endpoint or new cell lines; the cohort is neither family- nor study-disjoint._

Supporting fixed-prediction estimates were 0.660 for the dropout-normalized outcome, 0.656 (0.634-0.674) after excluding K562, and 0.618 (0.593-0.641) after excluding mapped development homologs. Thus, neither the documented K562 overlap nor mapped homologs wholly accounted for the observed agreement, but incomplete study and homology metadata preclude stronger independence claims.

Profile controls fitted and frozen using development data only were weaker than ExprDecay (Table 5). In the all-gene population, sorted-profile, marginal-profile, and mean-rank controls reached 0.409, 0.381, and 0.262, respectively. The same ordering held after post hoc protein-coding restriction and mapped-homolog exclusion. All control fits used development labels only; their differences do not identify context-specific decay mechanisms.

**Table 5.** RNADecayCafe controls fitted and frozen using development data only. Values are unweighted means of within-cell-line Spearman correlations. Within each population, the highest correlation is shown in bold; rows represent distinct analysis populations and are not ranked against one another.

| Population | **ExprDecay** | Sorted profile | Marginal profile | Mean-rank Ridge |
|---|---|---|---|---|
| All genes | **0.637** | 0.409 | 0.381 | 0.262 |
| Protein coding (post hoc) | **0.702** | 0.476 | 0.426 | 0.351 |
| Mapped homologs excluded | **0.618** | 0.387 | 0.375 | 0.246 |

Performance differed by profile availability. The 2,753 genes with nonzero profiles in all three sources reached 0.700 (0.677-0.720), whereas 1,993 genes with at least one all-zero or zero-filled profile reached 0.443 (0.399-0.483). Availability was strongly confounded with biotype: all 1,501 non-coding RNA genes and 400 of 401 pseudogenes lacked at least one nonzero profile, whereas 2,695 of 2,732 protein-coding genes had all three. A three-indicator availability Ridge reached 0.203 (0.170-0.235) across all genes but only 0.042 (0.005-0.079) within protein-coding genes. ExprDecay exceeded these controls by 0.434 (0.397-0.472) and 0.660 (0.617-0.703), respectively. Availability, therefore, contributes to all-gene stratification but does not account for protein-coding performance.

The post hoc protein-coding population reached 0.702 (0.678-0.722). Within it, TCGA/Toil alone reached 0.689, and HPA plus GTEx reached 0.619; cell-line correlations ranged from 0.580 in K562 to 0.789 in MCF7. Agreement was lower in the non-coding RNA (0.454) and pseudogene (0.399) strata. Across all 55 pairs of observed cell-line outcomes, the median Spearman correlation was 0.740 and the range was 0.508-0.852 over 587-1,549 shared genes. This concordance describes related but non-interchangeable outcomes and is not a performance ceiling.

### 3.4 Scoped sequence-model comparisons

In the post hoc nucleotide-embedding ablation, the frozen Nucleotide Transformer Ridge reached pooled *ρ* = 0.49585. Adding it as an eighteenth candidate increased pooled correlation from 0.85705 to 0.85814 (Δ*ρ* = 0.00109; conditional 95% mapped-family/current-locus-clustered interval, 0.00046-0.00175). The candidate entered all ten validation-selected blends, but the test-fold difference was positive in eight folds. This benchmark-conditional increment is numerically small and does not establish a practically meaningful or generalizable gain.

On the 12,766 shared benchmark rows, mean test-fold Spearman correlations were 0.857 for ExprDecay and 0.766 for released full Saluki; pooled correlations were 0.857 and 0.764. The pooled difference was 0.093 (conditional 95% mapped-family/current-locus-clustered interval, 0.084-0.101), and ExprDecay was higher in all ten folds. Each Saluki cycle also predicted 202 genes outside the ExprDecay-aligned set, so this is a same-row released-prediction contrast with unequal training universes, not a matched training comparison. Published mean-fold values of 0.696 for mRNA-LM and 0.675 for Saluki without the splice-site track were obtained on the full 12,919-record population and remain unpaired context.

Released Saluki checkpoints enabled a same-observation external comparison in an annotation-selected RNADecayCafe subset (Table 6). After excluding 213 genes present in the released Saluki feature-set proxy, the comparison included 2,590 genes and 9,613 observations. ExprDecay reached 0.694 and Saluki 0.617; the paired difference was 0.077 (0.048-0.108). Annotation eligibility and incomplete historical-training exclusion prevent population-level or general model-superiority claims.

**Table 6.** ExprDecay and Saluki on identical eligible RNADecayCafe observations. Values are unweighted means of within-cell-line Spearman correlations; within each population, the higher model correlation is shown in bold, and rows are not ranked against one another. Intervals are conditional family-cluster intervals for the paired difference. Annotation selection and proxy-training exclusion preclude claims about population-level or matched-training models.

| Population | Genes | **ExprDecay** *ρ* | Saluki *ρ* | Δ*ρ* (95% CI) |
|---|---|---|---|---|
| Annotation eligible, training proxy excluded | 2,590 | **0.694** | 0.617 | 0.077 (0.048-0.108) |
| K562 excluded | 2,491 | **0.709** | 0.631 | 0.078 (0.049-0.105) |
| Protein coding | 2,489 | **0.700** | 0.622 | 0.078 (0.048-0.108) |

Across partitions reconstructed from the mRNABench procedure, ExprDecay reached a mean test Pearson *r* = 0.856 on 12,737 aligned rows. Recomputing the metric on the 6,638 HomoloGene-mapped rows, whose mapped groups did not cross reconstructed roles, yielded *r* = 0.811; 6,099 rows remained unmapped, and training still included unmapped records. The 50 published model means on 12,939 rows ranged from 0.134 to 0.708, led by Orthrus-CM (0.708), Orthrus-large-6 (0.683), DilatedResNet (0.663), and Evo2-7B-base (0.658; Figure 5). Because historical assignments and an identical row set were unavailable, these values provide scale context rather than a joint ranking [23, 28].

**Fig. 5.**
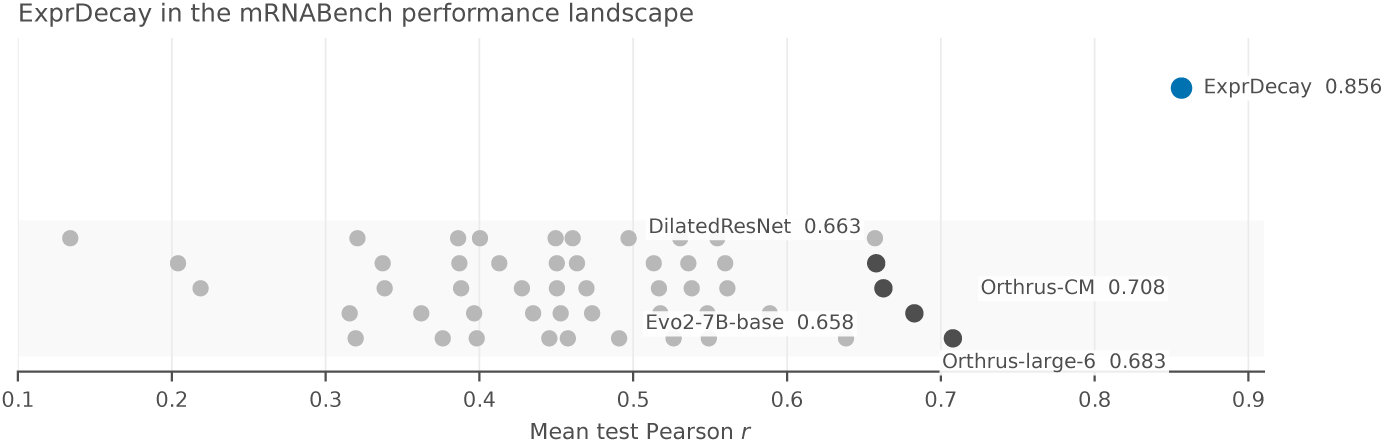
**_ExprDecay in the mRNABench model landscape._** _Mean test Pearson correlation for ExprDecay and 50 reported mRNABench models. ExprDecay and four leading reported models are labeled; remaining models are shown in gray. ExprDecay used reconstructed partitions of 12,737 aligned records, whereas published values used unavailable original assignments for 12,939 records and provide unpaired context. Vertical position separates points for readability and has no metric meaning._

## 4 Discussion

ExprDecay converts three public, ordered expression profiles into one gene-level relative-stability score through separately fitted source-specific learners, training-referenced rank calibration, and validation-guided convex blending. In a post hoc component check, the calibrated blend was descriptively higher than the validation-selected best individual candidate within the primary rotations (0.857 versus 0.845 mean test-fold *ρ*). Under those rotations, every benchmark target was excluded from fitting and selection for its own score. The resulting cross-fitted ranking agreed strongly with the consensus target, and frozen ExprDecay scores agreed with related RNADecayCafe rankings at current HGNC loci absent from development. Capacity-matched sorted profiles, fixed marginal summaries, source means, and availability indicators were all weaker; within the tested pipeline, preserving named-context assignment improved agreement beyond those context-free representations.

These profiles are best interpreted as gene signatures, not collections of context-specific half-lives. Prior mammalian measurements identified a component of transcript half-life conserved across examined systems and organized in part by gene function [4, 5]. Steady-state abundance nevertheless combines synthesis, processing, and degradation, whose genetic and regulatory determinants may be coupled [3, 14, 15]. ExprDecay may therefore reflect gene function, regulatory state, source coverage, and measurement precision. The analysis cannot separate these contributions, identify influential individual contexts, or show that expression determines RNA stability.

Source ablations require the same restraint. Removing TCGA/Toil produced the largest conditional loss after ensemble reselection, removing HPA produced a smaller loss, and removing GTEx produced essentially no change. The resources differ in dimension, cohort composition, coverage, and preprocessing, and each ablation reselected the ensemble. These results cannot be attributed specifically to cancer biology, tissue biology, or any individual context. The near-null GTEx increment means only that GTEx added little conditional on the other predictors and this model library. Accuracy was also lower among low-expression genes, but the analysis cannot distinguish biology from coverage or measurement precision.

RNADecayCafe provides scoped construct validation. All fitted candidate models, preprocessing objects, training-prediction CDF references, blend choices, and expression inputs were fixed before outcomes were examined. The same gene score agreed with related rankings across 11 observed cell lines despite heterogeneity among their outcomes. Agreement persisted after excluding K562 or mapped development homologs, so neither documented overlap wholly accounted for the result. The cohort is not fully family- or study-disjoint, however; it reuses the same expression resources, contains partial mapped-family overlap, includes one known K562 source-study overlap, and evaluates a different outcome from the development consensus. It also does not test prediction in unobserved cell types.

The external population differed sharply from development in biotype and source coverage. The initial all-gene estimate remains primary; the post hoc protein-coding restriction defines a narrower, better-aligned population rather than a replacement analysis. Non-coding RNA and pseudogene strata had poorer source coverage and lower agreement. Because profile availability was strongly coupled to biotype and zero filling conflated unmatched identifiers with measured all-zero profiles, neither the complete-profile stratum nor the availability-only control isolates a causal missingness effect. Claims beyond well-covered protein-coding genes remain tentative.

Comparator findings are similarly bounded. ExprDecay was numerically higher on shared released-Saluki benchmark predictions and on identical eligible RNADecayCafe observations, but the benchmark training universes differed and exact external Saluki training-label disjointness could not be established. The external contrast covered 2,590 of 4,746 genes, almost all protein-coding, after annotation-based eligibility and feature-set-proxy exclusion. Published mRNA-LM and mRNABench values used nonidentical populations or unavailable historical assignments. These results support numerical comparisons on defined rows, not the general superiority of expression over sequence models.

Nor do sequence and expression map cleanly onto cis and trans regulation. Sequence elements act through context-dependent translation, poly(A)-tail control, RNA structure, and RNA-binding proteins, while abundance can reflect both intrinsic features and regulatory state [6, 7, 9]. Adding one frozen Nucleotide Transformer representation and linear probe changed pooled correlation by approximately 0.001, a numerically small benchmark-conditional increment. Sequence-expression complementarity remains an open question requiring prespecified models, identical rows and endpoints, family-aware partitions, and comparable training universes.

Generalization is also limited by the inherited partition. Cross-fitting prevents direct reuse of a record’s target, but most mapped records belong to HomoloGene groups spanning test folds. The partially HomoloGene-blocked mRNABench reconstruction is a sensitivity analysis rather than an independent replication because many rows lacked mappings and historical assignments were unavailable. Model development against a public benchmark may introduce adaptive optimism. Externally, incomplete accession and homology metadata preclude exhaustive audits of family and study independence.

The intervals resample observed mapped-family or current-locus units with outcome-prediction pairs attached. They remain conditional on fixed predictions, cohort construction, analysis choices, inherited folds, and observed cell lines. They do not include model refitting or selection, alternative mappings, dataset ascertainment, or new studies and contexts. Both endpoints are gene-level aggregates, and the development score is unitless and relative. ExprDecay cannot estimate half-life in hours, resolve isoforms, predict gene-by-cell-line changes, identify causal decay mechanisms, or replace turnover assays. Family- and study-disjoint cohorts with independent expression resources are needed to test transport; transcript-resolved outcomes and matched sequence-expression models are needed to test isoform prediction and modality complementarity.

## 5 Conclusions

This study indicates that fixed public cross-context expression profiles contain predictive information about relative gene-level RNA stability. ExprDecay integrates HPA, GTEx, and TCGA/Toil through source-specific learners, training-referenced rank calibration, and validation-guided blending. Across 12,766 benchmark records, the resulting cross-fitted score reached pooled out-of-fold Spearman *ρ* = 0.857. In a post hoc descriptive component check, the calibrated blend also had a higher mean test-fold agreement than the validation-selected best individual candidate (0.857 versus 0.845). Each record’s target was excluded from fitting and selection for its own score, although the estimate remains conditional on the inherited, non-family-disjoint partition and the finalized model library.

The controls clarify the information represented by the score. A capacity-matched procedure in which context labels were removed by sorting each expression profile reached *ρ* = 0.552, and simpler marginal or mean summaries were weaker still. Preserving which expression value belonged to which named cell line, tissue, or tumor sample, therefore improved held-out agreement within the tested pipeline. Source ablations further showed that removing TCGA/Toil produced the largest conditional loss (Δ*ρ* = 0.091), removing HPA produced a smaller loss (Δ*ρ* = 0.009), and removing GTEx produced no measurable change. These differences are conditional on ensemble reselection and do not identify effects of cancer, tissue, or any individual biological context.

Frozen ExprDecay ensembles also agreed with related RNADecayCafe outcomes at current HGNC loci absent from development. Among 4,746 genes and 17,955 gene-cell-line observations, the mean within-cell-line Spearman correlation across 11 observed cell lines was 0.637. Agreement persisted after excluding K562 or mapped development homologs, so neither documented overlap wholly accounted for the result. This constitutes scoped construct validation at new loci, not proof of transport to independent gene families, studies, expression resources, or unobserved cell types.

Taken together, these findings support a gene-signature interpretation. ExprDecay does not treat an expression value as a direct measurement of decay; it learns recurring patterns across thousands of named contexts that are associated with a cross-study stability ranking. Source-specific fitting and rank calibration provide a practical way to combine heterogeneous atlases without assuming that their raw units or cohort structures are comparable. The frozen procedure can consequently prioritize additional mapped genes on a common relative scale when direct turnover measurements are unavailable. Its strongest evidence currently concerns well-covered protein-coding genes; poorer source coverage and lower agreement among non-coding RNAs and pseudogenes limit claims in those groups.

Accordingly, ExprDecay produces a dimensionless relative gene ranking rather than a half-life in hours, an isoform-specific estimate, a gene-by-cell-line response, or evidence that expression causally regulates decay. It complements rather than replaces direct turnover assays. Family- and study-disjoint evaluation with independently assembled expression resources is needed to establish broader transport. Transcript-resolved outcomes, new biological contexts, and prespecified matched sequence-expression models are also needed to test isoform prediction, context specificity, and the extent to which sequence and expression provide complementary information.

## Declarations

### Ethics approval and consent to participate

Not applicable.

## Consent for publication

Not applicable.

## Availability of data and materials

No new experimental data were generated for this study. Model development used the mRNA half-life benchmark distributed with mRNA-LM (Zenodo DOI: https://doi.org/10.5281/zenodo.14606043), which is based on the Saluki human half-life compendium (Zenodo DOI: https://doi.org/10.5281/zenodo.6326409) [9, 10]. Expression profiles were obtained from Human Protein Atlas v23.0 (https://v23.proteinatlas.org/about/download) [20], GTEx V8 (dbGaP: phs000424.v8.p2; https://gtexportal.org/home/downloads/adult-gtex/overview) [21], and TCGA Pan-Cancer data processed with the Toil pipeline (dbGaP: phs000178; https://toil.xenahubs.net) [22]. External evaluation used RNADecayCafe v1.1.0 (Zenodo DOI: https://doi.org/10.5281/zenodo.16884513) [13].

Sequence-model comparisons used mRNABench (https://huggingface.co/datasets/morrislab/rnahl-saluki-human) [23], Orthrus HomoloGene mappings (Zenodo DOI: https://doi.org/10.5281/zenodo.13910050) [27], and Nucleotide Transformer v2 (https://huggingface.co/InstaDeepAI/nucleotide-transformer-v2-50m-multi-species) [29]. Gene annotations were obtained from GENCODE release 29 (https://www.gencodegenes.org/human/release_29.html) [32] and the HGNC Complete Set (https://www.genenames.org/download/archive/) [26]. The code supporting this study is available at https://github.com/turgaybulut/ExprDecay.

## Competing interests

The authors declare that they have no competing interests.

## Funding

This research was funded by the Scientific and Technological Research Council of Turkey (TUBITAK) through the 1001 Program (Grant No. 125E217).

## Authors’ contributions

TB: Methodology, Software, Writing. ES: Conceptualization, Methodology, Writing. IK: Methodology. All authors read and approved the final manuscript.

## Acknowledgements

The authors thank the anonymous reviewers for their valuable suggestions.

## Notes

### Competing Interest Statement

The authors have declared no competing interest.

